# Ensemble graph attention networks for interpretable biomarker discovery in cancer transcriptomics

**DOI:** 10.64898/2026.12.08.772298

**Authors:** Nicholas Zarate, Paul Anderson, Jean M. Davidson

## Abstract

A persistent challenge in biomarker discovery is the irreproducibility of molecular signatures, driven partly by modeling approaches that treat molecular features as independent variables while ignoring the networked nature of biological systems. We present an interpretable ensemble graph attention framework for biomarker discovery that models patient-specific molecular states as relational graphs, integrating transcriptomic data with protein interaction, pathway, and co-expression networks. By grounding learning in biological network structure, the approach constrains the hypothesis space to biologically meaningful relationships. Permutation equivariance ensures that learned gene importance scores reflect network position rather than arbitrary input ordering, providing a structural basis for auditability. To address uncertainty arising from stochastic training, attention-derived evidence is aggregated across an ensemble of independently trained models, using majority consensus to distinguish reproducible biological signals from model-specific variance. Applied to breast cancer molecular subtyping, the framework reveals that all 106 high-confidence biomarkers occupy terminal network positions rather than functioning as hubs themselves, with the majority connected to established oncogenic regulators. These terminal reporters are mechanistically coupled to upstream pathway activity through regulatory circuits, providing a biological explanation for their reproducibility across independent models. We further demonstrate that graph-derived knowledge can be transferred into a simple 105-gene linear classifier that retains strong classification performance using expression measurements alone, establishing a principled pathway from complex graph-based discovery to deployable clinical tools.

## 1 Introduction

A central challenge in molecular biomarker discovery is the robust identification of reproducible signatures from high-dimensional biological data [1–3]. Modern transcriptomic profiling measures more molecular signals than ever before, yet this expanded dimensionality elevates false discovery rates and makes separating biological drivers from correlational noise progressively harder [4]. This problem is amplified when modeling approaches treat genes as independent features, discarding the relational structure through which gene regulatory programs operate. As a result, biomarker panels identified in discovery cohorts frequently fail to replicate in independent settings, limiting their translational utility.

The networked organization of biological systems offers a principled solution to this dimensionality challenge. Network medicine has established that cellular functions emerge from coordinated activity across interacting genes, proteins, and pathways rather than from individual molecular components acting in isolation [5, 6]. Cancer in particular represents systematic network disruption, with oncogenesis rewiring protein interactions and regulatory cascades at multiple scales [7, 8]. By embedding analytical approaches within biological network structures, we can impose meaningful constraints on the hypothesis space while preserving the relational context where disease phenotypes arise [9]. This network-based modeling approach reduces effective dimensionality through structured biological constraints rather than purely statistical solutions.

Graph neural networks provide a computational framework for learning directly over biological network structures [10, 11], yet existing approaches differ substantially in how they represent biological relationships. One prominent strategy constructs patient-patient similarity networks, where each node represents a patient and the model classifies based on inter-patient relationships. Models such as MOGONET, SUPREME, and MOGAT follow this strategy and excel at identifying population-level patterns, but they are less suited to modeling the specific molecular interactions within individual tumors [12–14]. A second approach treats genes as nodes in a shared biological network, with patient-specific molecular measurements supplied as node features. This gene-level strategy, used by frameworks such as EMOGI and related multimodal approaches [15, 16], grounds analysis in established biology but has been constrained by simpler architectures, single-relation networks, and post-hoc interpretability methods.

Graph Attention Networks address several limitations of earlier architectures by incorporating adaptive attention mechanisms that dynamically weight the importance of different neighbors during message passing [17]. Unlike fixed aggregation schemes, attention enables the model to learn which biological relationships are most informative for a given patient’s molecular profile. Importantly, GATs preserve permutation equivariance at the node level, ensuring that learned representations transform consistently under gene relabeling rather than depending on arbitrary feature ordering [18]. This symmetry alignment constrains the hypothesis space and reduces solution degeneracy, addressing a source of instability that affects models treating genes as ordered feature vectors. Attention weights further provide quantitative measures of gene importance, offering inherent interpretability that supports biomarker discovery applications where transparency is essential [19].

Here we present an ensemble graph attention framework for interpretable and reproducible biomarker discovery. We construct multi-relational patient graphs integrating protein-protein interactions, curated pathway relationships, and cohort-derived co-expression networks [20, 21]. To address instability from stochastic training, we aggregate attention-derived importance across independently trained models, using ensemble consensus to filter model-specific variance. Applied to breast cancer molecular subtyping as a case study, the framework reveals that reproducible biomarkers correspond not to established oncogenic hubs, but to the terminal network reporters connected to them. This finding challenges conventional assumptions in network medicine. It suggests that biomarker stability emerges from mechanistic coupling to regulatory circuits rather than from structural centrality. We further demonstrate that knowledge extracted from graph-based learning can be distilled into simple linear classifiers suitable for clinical deployment without substantial loss of accuracy. These results demonstrate a principled approach to biomarker discovery that prioritizes stability, interpretability, and biological coherence over predictive performance alone.

## 2 Results

### 2.1 Hybrid graph modeling yields robust held-out generalization

To establish a reliable foundation for downstream biomarker discovery, we compared three graph-based modeling strategies differing primarily in gene selection strategy: a knowledge-driven model restricted to cancer-associated genes, a data-driven model based on expression variance, and a Hybrid model integrating both gene sets. All models used the same GAT architecture, training protocol, and evaluation framework, enabling a controlled assessment of held-out generalization behavior (**Table 1**).

**Table 1.** Performance of OncoKB, variance and hybrid GAT ensembles. Model performance was evaluated using five-fold cross-validation within the development set. The five cross-validation models were then applied as an ensemble to an independent held-out test set. Cross-validation balanced accuracy is reported as mean *±* s.d. across folds, with 95% confidence intervals shown for cross-validation summary metrics. Held-out test metrics are reported with 95% confidence intervals from 10,000 bootstrap resamples. The generalization gap is cross-validation balanced accuracy minus held-out balanced accuracy, so positive values indicate lower held-out performance. BA, balanced accuracy; AUROC, area under the receiver operating characteristic curve; AUPR, area under the precision–recall curve; ECE, expected calibration error.

|  | **OncoKB**<br>Knowledge-driven | **Variance**<br>Data-driven | **Hybrid**<br>Integrated |
|---|---|---|---|
| **Development set** |  |  |  |
| CV BA, mean ± s.d. | 0.7641 ± 0.0267 | **0.8021** ± **0.0138** | 0.7936 ± 0.0204 |
| CV BA, 95% CI | (0.7375, 0.7810) | (**0.7890**, **0.8137**) | (0.7768, 0.8125) |
| CV AUROC, 95% CI | 0.9439<br>(0.9332, 0.9515) | **0.9507**<br>(**0.9434**, **0.9571**) | 0.9500<br>(0.9438, 0.9561) |
| CV AUPR, 95% CI | 0.8057<br>(0.7754, 0.8359) | **0.8351**<br>(**0.7982**, **0.8570**) | 0.8309<br>(0.8020, 0.8559) |
| **Held-out test set** |  |  |  |
| BA, 95% CI | 0.7592<br>(0.7069, 0.8109) | 0.7579<br>(0.7056, 0.8081) | **0.7919**<br>(**0.7415**, **0.8383**) |
| AUROC, 95% CI | 0.9543<br>(0.9394, 0.9671) | 0.9493<br>(0.9335, 0.9632) | **0.9586**<br>(**0.9459**, **0.9700**) |
| AUPR, 95% CI | 0.8410<br>(0.7925, 0.8873) | 0.8411<br>(0.7953, 0.8832) | **0.8667**<br>(**0.8249**, **0.9039**) |
| **Generalization** |  |  |  |
| BA gap, CV minus test | 0.0049 | 0.0442 | **0.0016** |
| **Calibration** |  |  |  |
| ECE | 0.0564 | **0.0394** | 0.0473 |
| Brier score | 0.3432 | 0.3348 | **0.3156** |

During five-fold cross-validation on the development set, the Variance model achieved the highest balanced accuracy, AUROC, and AUPR, although the Hybrid model performed comparably and exceeded the knowledge-driven OncoKB model across all cross-validation metrics. On the independent held-out test set, however, the three models showed different generalization patterns.

The Hybrid model achieved the strongest held-out performance across balanced accuracy, AUROC, and AUPR, with a held-out balanced accuracy of 0.7919 compared with 0.7592 for the OncoKB model and 0.7579 for the Variance model. Although the Variance model achieved the highest cross-validation balanced accuracy, its held-out balanced accuracy decreased by 4.4 percentage points. In contrast, the Hybrid model showed a near-zero CV-to-test gap of 0.16 percentage points, with no significant evidence of a generalization gap (*p* = 0.879). The Hybrid model also achieved the highest held-out AUROC and AUPR, further supporting its performance on independent held-out patients (**Table 1**).

The Hybrid model was therefore selected for subsequent attention-based biomarker analyses because it provided the strongest held-out performance while maintaining a near-zero CV-to-test gap.

### 2.2 Ablation analysis of Hybrid model components

To evaluate the contribution of relational structure and node-level feature composition, we performed ablation studies on the Hybrid graph attention model while holding the training protocol and data splits constant across conditions (**Table 2**).

**Table 2.** Ablation analysis of Hybrid model components. Performance was evaluated by five-fold cross-validation using the full Hybrid model retrained under the ablation experimental conditions as the baseline. Balanced accuracy (BA) is reported as the mean across folds with 95% confidence intervals. Changes are calculated relative to the full baseline model, so positive values indicate lower performance after ablation. AUROC, area under the receiver operating characteristic curve; AUPR, area under the precision–recall curve.

| **Category** | **Ablation** | **CV BA** | **95% CI** | **ΔBA** | **ΔAUPR** |
|---|---|---|---|---|---|
| **Baseline (full model)** |  | **0.8000** | **[0.7834, 0.8201]** | – | – |
| Nodal Features | Expression Only | 0.5588 | [0.5014, 0.6192] | 0.2412 | 0.2883 |
|  | Topology Only | 0.2000 | [0.2000, 0.2000] | 0.6000 | 0.6177 |
| Edge Relations | PPI Only | 0.7361 | [0.6840, 0.7810] | 0.0638 | 0.0778 |
|  | COEXP Only | 0.7892 | [0.7512, 0.8201] | 0.0108 | 0.0091 |
|  | KEGG Only | 0.7157 | [0.6657, 0.7547] | 0.0842 | 0.0936 |
|  | No PPI | 0.7895 | [0.7708, 0.8046] | 0.0104 | 0.0103 |
|  | No COEXP | 0.7349 | [0.6620, 0.7926] | 0.0651 | 0.0821 |
|  | No KEGG | 0.7901 | [0.7610, 0.8156] | 0.0099 | 0.0060 |

The full multi-relational model achieved the highest cross-validation balanced accuracy in the ablation experiment (BA = 0.8000; 95% CI, 0.7834–0.8201). Among edge-removal experiments, removing co-expression edges produced the largest decrease in balanced accuracy (BA = 0.7349), whereas removing PPI or KEGG edges had smaller effects (BA = 0.7895 and 0.7901, respectively).

Single-edge-type ablations showed a similar pattern. The co-expression-only model retained performance closest to the full model (BA = 0.7892), whereas PPI-only and KEGG-only models showed larger decreases (BA = 0.7361 and 0.7157, respectively). These results identify co-expression as the strongest individual relational component in the Hybrid graph.

Feature ablations showed that expression and topology features contributed distinct information. Expression-only input reduced balanced accuracy to 0.5588, while topology-only input produced chance-level performance (BA = 0.2000). Because the expression-only model retained graph structure and message passing, the decrease reflects the contribution of explicit topological node features rather than the complete removal of graph-based learning.

### 2.3 Ensemble attention identifies reproducible gene importance signals

To identify molecular features that contribute reproducibly to subtype classification, we developed a comprehensive attention analysis framework that aggregates evidence across the five cross-validated models. Unlike static feature selection methods, graph attention networks generate dynamic, instance-specific weights during inference. For every patient sample in the validation set, the corresponding graph was passed through the ensemble, and attention coefficients were extracted for all genes across the three relation-specific layers (PPI, COEXP, KEGG) for each of the five models. These raw weights were degree-normalized to mitigate topological bias and averaged across the patient cohort to define global gene importance for each model.

Of the 2,594 genes included in the Hybrid graph, 2,067 genes received sufficient attention signal for downstream analysis. Gene importance was aggregated within each model by averaging degree-normalized attention values across valid edge types, and a vote-based consensus procedure was then applied. A gene was assigned one vote if it ranked among the top 100 most important genes in a given model.

This ensemble aggregation identified 106 genes that achieved consensus in at least three of the five models, representing 5.1% of genes with measurable attention signal and 4.1% of the total Hybrid gene set (**Table 3**; full gene list in **Extended Data Table 3**). Among these, 55 genes achieved unanimous consensus across all five models, 32 genes achieved strong consensus in four models, and 19 genes achieved moderate consensus in three models (**Table 3**). The observed vote distribution indicates substantial agreement across independently trained models, despite stochastic variation in training and data partitioning.

**Table 3.** Ensemble consensus and network architecture of high-confidence candidate biomarkers. Vote-based consensus across five independent models identified 106 genes achieving moderate to unanimous agreement (*≥* 3 votes). Network topology analysis revealed three distinct architectural classes. The predominant pattern (66.0%) consists of terminal reporters monitoring regulatory hubs. A distinct subset forms “closed modules”, self-contained triplets where a central hub (degree 2) connects exclusively to consensus genes, representing isolated functional units.

| **Analysis Layer** | **Category** | **Gene Count** | **Description & Key Examples** |
|---|---|---|---|
| **Ensemble Consensus**<br>(Evidence Strength) | **Unanimous (5/5)** | 55 | Ranked in top 100 by all five models; highest reproducibility.<br>Examples: NR2E3, SOX11, ERRFI1, LAPTM4B, CITED1 |
|  | **Strong (4/5)** | 32 | Ranked in top 100 by four of five models; highly reliable candidates.<br>Examples: SCGN, MYO5A, HOXB-AS3, CDC42EP5 |
|  | **Moderate (3/5)** | 19 | Ranked in top 100 by three of five models; strong supporting candidates.<br>Examples: CAP2, KRT86, CLPSL1, COL4A5 |
|  | **Total Consensus** | **106** | **Genes achieving moderate to unanimous consensus.** |
| **Network Architecture**<br>(Topological Pattern) | **Hub–Terminal** | 70 | Terminal nodes (degree 1) connecting to regulatory hubs not themselves identified as consensus biomarkers. Includes two dual-evidence genes (S100A14 and S100A16) connected via both PPI and COEXP.<br>Examples: NR2E3→ESR1, ERRFI1→EGFR, ARID3A→TP53 |
|  | **Closed Modules** | 8 | Self-contained triplets where a central hub (degree 2) connects *only* to consensus genes, forming 4 isolated functional units.<br>Examples: CST1/CST5 (via CST2), STEAP1B/STEAP2 (via STEAP1) |
|  | **Isolated Pairs** | 28 | Direct bidirectional pairs forming 14 symmetric connections with no other graph connections.<br>Examples: ELF3↔ELF4, CLPSL1↔CLPSL2 |

Pairwise model agreement analysis further supported the reproducibility of these importance signals, with substantial overlap observed among the top-ranked genes selected by each model (**Extended Data Table 1**).

Analysis of degree-normalized attention allocation across the ensemble revealed a structured hierarchy in how the model utilized different biological network layers and feature types. After correcting for hub connectivity bias, protein-protein interaction edges accounted for the largest proportion of attention at 62.5%, followed by co-expression edges at 32.9% and KEGG pathway edges at 4.6%. This distribution is consistent with the terminal reporter architecture of consensus biomarkers, the majority of which connect to their regulatory hubs through physical protein interaction edges rather than co-expression or pathway co-membership.

These results demonstrate that aggregating attention weights across an ensemble of permutation-equivariant graph models yields a compact and reproducible set of gene importance signals. All subsequent analyses focus on this high-consensus gene set, using ensemble agreement as a prerequisite for downstream biological interpretation.

### 2.4 Reproducible biomarkers exhibit terminal network architectures

To characterize the network context of reproducible gene importance signals, we analyzed the local connectivity patterns of the 106 ensemble-consensus genes. All 106 exhibited degree-one connectivity, occupying terminal positions within the network (**Table 3**).

Within the terminal gene set, three distinct architectural patterns were observed. The predominant pattern comprised 70 hub–terminal reporters, each connecting to a single regulatory hub not itself selected as a biomarker. Representative examples include ARID3A connected to TP53, DUSP5 connected to MAPK3, and ERRFI1 connected to EGFR (**Table 3**; **Table 4**).

**Table 4.** Hub connectivity analysis of the top 20 consensus genes ranked by average attention. All top 20 genes exhibit terminal node topology (degree = 1), each connecting to a single high-degree regulatory hub. This confirms the model prioritizes pathway reporters (terminal nodes) over the master regulators themselves (hubs).

| **Gene** | **Votes** | **Degree** | **Connected Hub** | **Hub Deg.** | **Edge Type** |
|---|---|---|---|---|---|
| *ER/Luminal & FOXA1 Transcriptional Reporters* |  |  |  |  |  |
| NR2E3 | 5 | 1 | ESR1 | 122 | COEXP |
| SOX11 | 5 | 1 | ESR1 | 122 | COEXP |
| BX647938 | 5 | 1 | FOXA1 | 58 | COEXP |
| MAP3K21 | 5 | 1 | FOXA1 | 58 | COEXP |
| *EGFR & MAPK Pathway Feedback* |  |  |  |  |  |
| ERRFI1 | 5 | 1 | EGFR | 131 | PPI |
| LAPTM4B | 5 | 1 | EGFR | 131 | PPI |
| DUSP2 | 5 | 1 | MAPK3 | 124 | PPI |
| DUSP5 | 5 | 1 | MAPK3 | 124 | PPI |
| KIAA1549 | 5 | 1 | BRAF | 86 | PPI |
| *Chromatin & Transcriptional Regulation* |  |  |  |  |  |
| CITED1 | 5 | 1 | EP300 | 108 | PPI |
| HIRA | 5 | 1 | H3-3B | 68 | PPI |
| ARID3A | 5 | 1 | TP53 | 144 | PPI |
| *ECM & Adhesion* |  |  |  |  |  |
| CHAD | 5 | 1 | ITGB1 | 98 | PPI |
| NPNT | 5 | 1 | ITGB1 | 98 | PPI |
| *Metabolism & DNA Repair* |  |  |  |  |  |
| ATP5MK | 5 | 1 | ATP5F1C | 75 | PPI |
| PARP3 | 5 | 1 | GZMB | 76 | PPI |
| ACP5 | 5 | 1 | CTSK | 86 | PPI |
| *Other* |  |  |  |  |  |
| MSMB | 5 | 1 | GZMK | 79 | PPI |
| SLC4A11 | 5 | 1 | COL8A2 | 70 | PPI |
| BTG3 | 5 | 1 | MLPH | 55 | COEXP |

These hubs represent established oncogenic regulators: the most frequently mutated tumor suppressor in breast cancer TP53 [22], the central RAS/RAF/MEK/ERK kinase MAPK3 [23], and the epidermal growth factor receptor EGFR that drives proliferation in basal-like tumors [24].

A second pattern comprised 8 genes organized into four closed modules, where a low-degree hub connects exclusively to two consensus genes forming an isolated functional unit. A third pattern comprised 28 genes arranged as 14 isolated pairs with direct bidirectional connections. S100A14 and S100A16 represented the only instances of dual-network evidence among terminal genes, each receiving attention through both protein interaction and co-expression edges. (**Table 3**).

These architectural patterns were consistent across consensus tiers, with genes achieving unanimous, strong, and moderate agreement exhibiting similar distributions of terminal network roles, indicating that peripheral reporter status reflects a stable property of reproducible importance signals rather than a function of vote threshold (**Table 3**).

### 2.5 Dual-ranking framework separates mechanistic stability from diagnostic discriminative power

To distinguish stable mechanistic importance from subtype-specific discriminative signal, the 106 ensemble-consensus genes were ranked using two complementary strategies applied to the same gene set. Mechanistic ranking ordered genes hierarchically by ensemble vote count and then by average degree-normalized attention score. Diagnostic ranking ordered genes by attention range, defined as the difference between maximum and minimum mean attention values across subtypes (**Figure 2**).

**Fig. 1.**
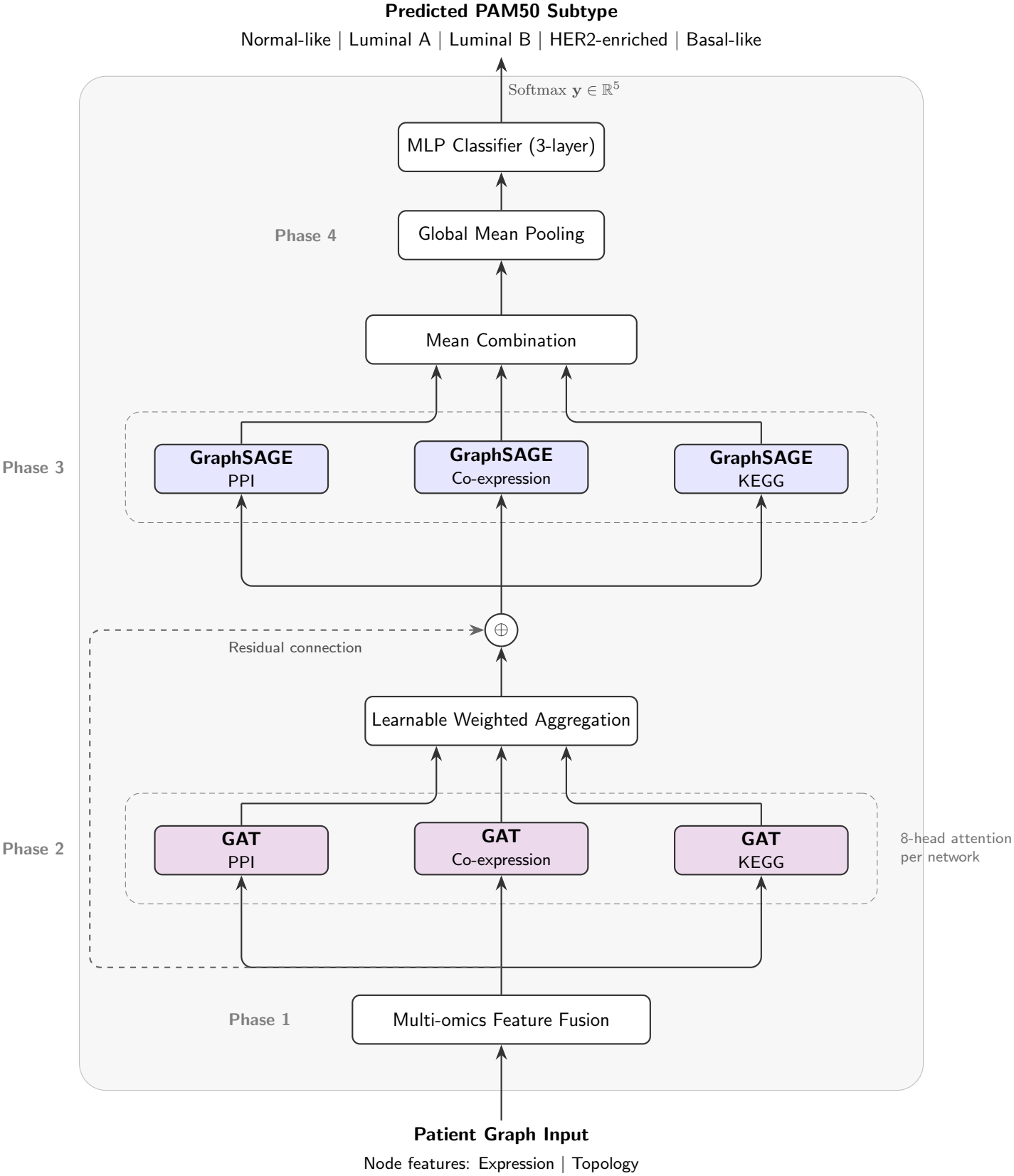
Multi-relational Graph Attention Network architecture for patient-specific breast cancer subtyping. Patient-specific gene graphs with expression and topological node features are processed through four phases. Phase 1 fuses multi-omics features through modality-specific projections. Phase 2 applies three parallel 8-head Graph Attention layers, one per biological network (protein-protein interaction, co-expression, and KEGG pathways), whose outputs are combined via learnable weighted aggregation with a residual connection preserving the original node representations. Phase 3 refines node embeddings through parallel two-layer GraphSAGE blocks operating over the same three network modalities. Phase 4 applies global mean pooling to produce a single graph-level embedding per patient, which a three-layer MLP classifier transforms into softmax probabilities over the five PAM50 molecular subtypes.

**Fig. 2.**
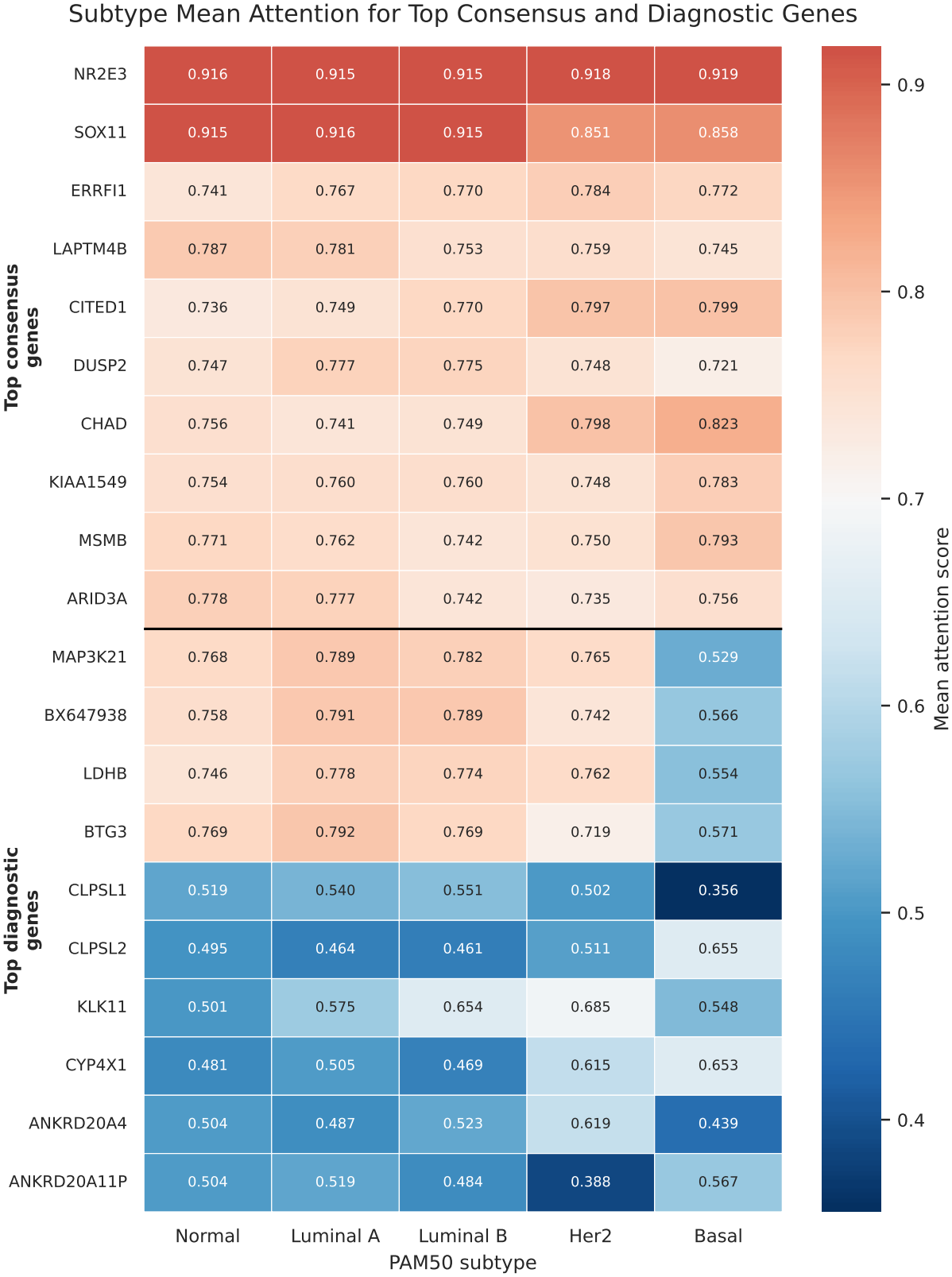
Subtype-specific attention patterns among top consensus and diagnostic genes. Mean GAT attention scores across PAM50 subtypes for the top 10 consensus genes ranked by average attention (upper cluster) and the top 10 diagnostic genes ranked by subtype attention range (lower cluster). Consensus genes exhibit uniformly elevated attention across all subtypes. Among diagnostic genes, large attention ranges are driven primarily by depletion in a single subtype rather than broad cross-subtype enrichment.

The highest-ranked mechanistic genes exhibited uniformly elevated attention with low cross-subtype variability. NR2E3, SOX11, ERRFI1, LAPTM4B, and CITED1 each achieved unanimous ensemble consensus and terminal node topology, functioning as stable pan-subtype reporters of core oncogenic processes. NR2E3 and SOX11 both connect to ESR1 through co-expression edges, representing transcriptional programs organized around estrogen receptor activity. ERRFI1 and LAPTM4B both connect to EGFR through protein interaction edges, representing signaling control at the epidermal growth factor receptor. NR2E3 exhibited the lowest attention range of any consensus gene (0.004), indicating the most uniform importance signal across all five molecular subtypes. CITED1 connects to EP300, reflecting estrogen receptor transcriptional co-activation (**Figure 2**).

In contrast, the top diagnostic genes displayed large attention ranges indicating strong subtype-dependent importance. MAP3K21, BX647938, LDHB, BTG3, and CLPSL1 exhibited marked differences in attention across molecular subtypes despite overlapping ensemble consensus levels with mechanistic genes (**Figure 2**).

Comparison of the two rankings revealed limited overlap, with only 23 genes appearing in the top 50 positions of both ranked lists (Jaccard similarity = 0.299), indicating that mechanistic stability and diagnostic discriminative power capture different dimensions of biological relevance.

Subtype-specific attention patterns confirmed this separation. Mechanistic genes exhibited uniformly elevated attention across all molecular subtypes, whereas diagnostic genes showed attention ranges driven primarily by marked depletion in one or two subtypes rather than broad cross-subtype enrichment (**Figure 2**).

### 2.6 Translation of ensemble biomarkers into a diagnostic panel

To assess whether knowledge extracted from graph-based models can be transferred into deployable diagnostic tools, we performed a proof-of-concept distillation of the 106 ensemble-consensus genes into a simple linear classifier. Two gene prioritization strategies were evaluated using the same candidate set: Pool A ordered genes by mechanistic stability using ensemble vote count followed by average degree-normalized attention, and Pool B ordered genes by diagnostic discriminative power using attention range across molecular subtypes.

Panel size and model type were selected within a 5 × 3 nested cross-validation framework on the development cohort. Both strategies selected logistic regression models using expression-only features. Data-driven panel size selection converged on 105 genes for Pool A and 106 genes for Pool B, with a gene set overlap of 0.991 (Jaccard similarity), indicating that both prioritization strategies identified essentially the same candidate genes from the consensus set. The Pool A panel was selected as the final diagnostic signature, referred to as GAT-105, on the basis of mechanistic prioritization. On the independent holdout cohort, the GAT-105 panel achieved a balanced accuracy of 0.736 (95% CI [0.681, 0.789]), AUROC of 0.921, AUPRC of 0.773, and macro F1 of 0.740 (**Table 5**). Knowledge distillation from the full graph attention model to the expression-based panel incurred a 5.5 percentage point decrease in balanced accuracy relative to the full Hybrid GAT model, with substantially reduced model complexity (**Table 5**).

**Table 5.** Performance of the GAT-105 diagnostic panel on the holdout cohort. The GAT-105 panel was derived from the 106 ensemble-consensus genes using mechanistic ranking and logistic regression with expression-only features. Holdout metrics are reported with 95% confidence intervals from 10,000 bootstrap resamples. Full Hybrid GAT model performance is shown for reference. BA, balanced accuracy; AUROC, area under the receiver operating characteristic curve; AUPRC, area under the precision–recall curve.

|  | **GAT-105 Panel** | **Full Hybrid GAT** |
|---|---|---|
| **Holdout test set** |  |  |
| BA, 95% CI | 0.736 [0.681, 0.789] 0.7919 [0.7415, 0.8383] |  |
| AUROC, 95% CI | 0.921 [0.901, 0.939] | 0.9615 [0.9489, 0.9724] |
| AUPRC, 95% CI | 0.773 [0.727, 0.825] | 0.8747 [0.8341, 0.9109] |
| Macro F1, 95% CI | 0.740 [0.689, 0.788] | – |
| **Knowledge distillation** |  |  |
| BA decrease | 5.5 percentage points |  |

Subtype-specific performance revealed expected heterogeneity across molecular classes. The panel achieved highest precision for Basal-like tumors (precision 0.94, recall 0.81), consistent with the distinct transcriptional profile of this aggressive subtype. Luminal B demonstrated balanced performance (precision 0.70, recall 0.79), while Luminal A showed moderate recall (0.71) with misclassifications distributed between Luminal B and Normal-like. HER2-enriched tumors showed moderate performance across both metrics (precision 0.70, recall 0.73). The Normal-like subtype exhibited the greatest classification challenge (precision 0.63, recall 0.63), likely reflecting both its status as the smallest subtype in the cohort and the ongoing debate about whether Normal-like represents a distinct biological class or a technical artifact of stromal contamination.

## 3 Discussion

### 3.1 Symmetry, permutation equivariance, and stability in biomarker discovery

A persistent challenge in biomarker discovery is feature instability, often attributed to biological noise or cohort heterogeneity. Our results point to a structural cause arising from a mismatch between the symmetries of biological data and the inductive biases of standard models. While gene expression represents an unordered collection, traditional models treat it as an ordered vector, producing unstable feature weights and poor reproducibility even when classification accuracy remains high. Beyond stability, this mismatch has consequences for clinical trust, as importance scores that depend on arbitrary input ordering rather than biological relationships cannot be reliably distinguished from implementation artifacts by practitioners.

Graph neural networks introduce a corrective inductive bias by treating genes as nodes embedded in a relational context rather than as independent coordinates [18]. By employing permutation-equivariant message passing, these models ensure that gene importance is tied to local network context rather than an arbitrary index position, constraining the hypothesis space and reducing solution degeneracy. This property further supports clinical trustworthiness, as attention weights derived from equivariant models reflect network position rather than implementation-dependent input ordering, making gene importance scores interpretable and auditable across analytical contexts. Classifiers like PAM50 offer a useful comparison [25]. They achieve reproducibility by largely avoiding unconstrained learning, instead relying on fixed gene sets and centroid averaging. Our graph-based approach occupies an intermediate position, preserving the expressive power to model complex relationships while enforcing symmetry where biologically appropriate. Permutation equivariance constrains the solution space architecturally, while ensemble consensus filters residual variance arising from stochastic training, together providing complementary and non-redundant stability mechanisms.

### 3.2 Terminal network reporters as reproducible biomarkers

A central observation of this study is that all 106 reproducible biomarkers occupy terminal network positions connected to regulatory hubs rather than functioning as hubs themselves. This architectural pattern can be understood through the dual-direction logic of message passing in graph attention networks. In the hub-to-terminal direction, terminal nodes receive information from their single connected hub during neighborhood aggregation, producing an undiluted representation of hub activity. In the terminal-to-hub direction, messages from terminal reporters compete against signals from all other hub neighbors to achieve high attention scores. The consistent prioritization of terminal-to-hub edges indicates that the model learned to favor these undiluted signals over the more complex inputs arriving from highly connected nodes. Network neighbor analysis validated the biological relevance of these learned connections. The transcriptional regulators NR2E3 and SOX11 both connect to ESR1, the estrogen receptor gene that defines hormone receptor-positive breast cancer [26, 27].

The MAPK pathway phosphatases DUSP5 and DUSP2 both connect to MAPK3, a central kinase frequently dysregulated across cancer subtypes [23, 28]. ERRFI1 connects directly to EGFR, the epidermal growth factor receptor driving proliferation in basal-like tumors [24, 29]. LAPTM4B also connects to EGFR through protein interaction edges, with elevated expression associated with lymph node metastasis and aggressive tumor behavior in breast cancer [30]. ARID3A connects to TP53, the most frequently mutated tumor suppressor in breast cancer [22]. Across these cases, the ensemble independently converged on terminal genes reporting the activity of validated oncogenic regulators (**Table 4**).

The architectural subclasses observed among terminal reporters further support this interpretation. The predominant pattern of 70 hub–terminal reporters was complemented by 8 genes in four closed modules, where a low-degree hub connects exclusively to two consensus genes, and 28 genes arranged as 14 isolated pairs with direct bidirectional connections, indicating that the model captures recurring measurement motifs rather than isolated gene effects.

The absence of hubs from the consensus biomarker set does not imply that these regulators are unimportant for disease progression. Rather, it reflects a fundamental difference between biological sensors and biological effectors. Hub genes function as effectors that exert control over network dynamics, but their expression is buffered by compensatory mechanisms and redundant regulatory inputs. Terminal genes function as sensors that respond to upstream pathway activation, and their expression varies more directly with disease-relevant biological states. The ensemble attention framework prioritizes genes whose expression reliably reports on pathway activity rather than genes that exert maximal control, aligning biomarker selection with the goal of stable measurement rather than mechanistic influence.

This finding engages with foundational assumptions in network medicine. Traditional approaches often prioritize hubs as therapeutic targets based on structural centrality [5]. Our results suggest a complementary principle for biomarker discovery. When the objective is reproducible classification, stable signals arise from transcriptional reporters and downstream pathway readouts rather than from the central regulators that remain clinically and therapeutically important.

### 3.3 Regulatory circuits underlying biomarker reproducibility

The systematic enrichment of negative feedback regulators and transcriptional co-regulators among consensus genes reveals a unifying biological principle underlying biomarker reproducibility. Consensus genes function predominantly in regulatory circuits with their connected hubs rather than as independent pathway components, and it is this mechanistic coupling that enforces expression stability across diverse measurement contexts.

The negative feedback architecture creates inherently stable biomarker signals through inverse pathway coupling. ERRFI1 illustrates this principle directly. In luminal breast cancers with low EGFR pathway activity, ERRFI1 expression remains low because feedback inhibition is unnecessary. In basal-like tumors where EGFR drives proliferation, cells upregulate ERRFI1 to dampen excessive signaling [31], creating elevated expression proportional to pathway activation. This feedback coupling is mechanistically enforced rather than merely correlational, ensuring that ERRFI1 tracks EGFR activity across diverse measurement contexts, patient populations, and therapeutic perturbations.

Biological redundancy provides an additional reproducibility mechanism. DUSP5 and DUSP2 both achieved unanimous consensus and both connect exclusively to MAPK3, despite being encoded on different chromosomes. These dual-specificity phosphatases dephosphorylate both threonine and tyrosine residues on MAPK3, serving as primary negative regulators controlling ERK signaling duration and intensity [23]. The co-selection of both phosphatases suggests the model learned that corroborating evidence of pathway state from independent measurements improves discriminative robustness against technical noise or biological variation affecting individual gene measurements.

Transcriptional co-regulator pairs demonstrate a parallel principle. NR2E3 and SOX11 both achieved unanimous consensus and both connect to ESR1 through co-expression edges. NR2E3 functions as an upstream transcriptional regulator of ESR1, directly binding to its promoter [32], while SOX11 regulates stem cell-like properties and epithelial-mesenchymal transition through suppression of the estrogen receptor pathway and is associated with ductal carcinoma in situ progression and recurrence [33–35]. The co-selection of both genes suggests the model learned that luminal-basal discrimination benefits from multiple transcriptional readouts of the same master regulator.

The CITED1 to EP300 relationship exemplifies signal amplification through regulatory cascades. EP300 is a histone acetyltransferase serving as a transcriptional co-activator for the estrogen receptor. CITED1 functions as a selective co-activator that stabilizes the interaction between the estrogen receptor and EP300 [36], meaning CITED1 expression reports on EP300 activity, which in turn reports on ER signaling. Small changes in upstream ER activity propagate through EP300 and manifest as larger, more measurable changes in CITED1 expression.

These regulatory circuits share a common property in that their expression is mechanistically coupled to upstream pathway activity rather than simply correlated with disease state. By embedding genes within learned regulatory contexts, the framework prioritizes signals whose stability is biologically constrained, providing a mechanistic basis for reproducible biomarker discovery.

### 3.4 Ensemble attention as a biomarker discovery engine

While permutation equivariance provides architectural stability, ensemble consensus addresses a complementary source of variance. In high-dimensional biological settings, correlated gene programs allow multiple explanations to support similar predictions, and vote-based aggregation identifies signals that recur across independently trained models while de-emphasizing those appearing in isolated runs.

The dual-ranking framework clarifies the role of ensemble attention in separating distinct notions of importance. Mechanistic ranking prioritizes genes whose importance is stable across models and molecular subtypes, identifying pathway reporters that capture shared oncogenic processes. Diagnostic ranking highlights genes whose importance varies across subtypes and contributes to classification. The limited overlap between these rankings demonstrates that stability and discriminative utility capture different aspects of biological relevance. A distinction particularly important in high-dimensional settings where focusing on discriminative performance alone can produce feature sets that are unstable across models and cohorts.

The ensemble should therefore be viewed not as a method for improving predictive accuracy, but as a framework for biomarker discovery that emphasizes reproducibility and careful interpretation in settings where multiple biological explanations are plausible.

### 3.5 From interpretable discovery to deployable models through knowledge distillation

The modeling choices in this study were guided by interpretability as a primary objective, with design decisions at each stage favoring transparency and reproducibility over architectural complexity.

The translation of ensemble-derived biomarkers into simple linear classifiers was therefore not a post hoc simplification but an intended endpoint. Linear models were chosen for their transparency and suitability for clinical use. The GAT-105 panel achieved a held-out balanced accuracy of 0.736 compared to 0.7906 for the full Hybrid model, corresponding to a 5.5 percentage-point decrease (**Table 5**). This result suggests that the attention framework distilled structured biological knowledge into a transparent and biologically coherent representation while retaining much of the full model’s predictive performance, with the principal reduction in complexity arising from the shift from graph-based inference to a simple linear classifier rather than from gene set reduction.

Importantly, this distillation does not suggest that graph topology is unnecessary. Network context plays a critical upstream role by shaping which features are selected and how importance is evaluated. Once a stable and biologically coherent gene set has been identified, simpler models can leverage this prior structure without requiring access to the original graph, clarifying the role of graph models as tools for discovery while reserving deployment for models that are easier to interpret and maintain.

Taken together, these results show that interpretability and predictive performance can be jointly supported in biomarker discovery. By treating interpretability as a design constraint rather than an afterthought, complex graph-based learning can be used to extract reliable biological signals that remain effective when transferred to simple, deployable models.

### 3.6 Biological coherence and external consistency of discovered biomarkers

Beyond architectural and statistical stability, the ensemble-derived biomarkers align with known biological organization. Consensus genes consistently mapped to regulatory hubs and pathway components associated with breast cancer biology, spanning signaling, transcriptional regulation, chromatin remodeling, metabolism, and tumor microenvironment. These associations arise from learned network representations rather than explicit supervision, reflecting biologically meaningful relationships rather than spurious correlations.

The functional diversity of consensus genes demonstrates that terminal reporter selection captured comprehensive cancer biology rather than a single pathway axis. FAT1 connects to CTNNB1 in the Wnt signaling pathway, a major axis of dysregulation in triple-negative and metaplastic breast cancers [37]. ZBTB7A and ELMSAN1 both connect independently to HDAC1, a histone deacetylase that is a validated therapeutic target in breast cancer with inhibitors in active clinical development [38]. This convergence of two independent reporters on the same chromatin hub mirrors the DUSP5/DUSP2 redundancy observed for MAPK3, suggesting the model repeatedly learned that corroborating evidence from independent terminal reporters improves discriminative robustness. NPNT and CHAD both connect to the integrin hub ITGB1, capturing tumor microenvironment interactions involved in breast cancer progression and metastasis [39**?**]. ATP5MK connects to the mitochondrial ATP synthase subunit ATP5F1C, representing metabolic reprogramming as an additional biological dimension of subtype identity [40]. Full functional annotation of all consensus gene-hub relationships is provided in **Extended Data Table 2**.

The segregation of biomarkers by network edge type provides additional validation of biological coherence. Protein-protein interaction edges identified post-translational modulators such as DUSP5, DUSP2, and ERRFI1 that physically interact with signaling proteins, capturing direct regulatory relationships. Co-expression edges identified transcriptional coordinators such as SOX11, NR2E3, and H19 that co-vary with their regulatory hubs, capturing coordinated transcriptional programs. The model learned to match biological evidence type to gene functional class, with post-translational relationships emerging through protein interaction edges and transcriptional relationships emerging through co-expression patterns.

The identification of closed modules and isolated pairs further demonstrates that the model captured multiple types of biological relationships beyond hub-terminal architecture. Four closed modules comprising 8 genes were identified, where pairs of consensus genes connect through low-degree hubs forming isolated functional units. CST1 and CST5 connect via CST2 within the cystatin protease inhibitor family, a module relevant to tumor invasion and extracellular matrix remodeling [41]. Fourteen isolated pairs comprising 28 genes exhibited symmetric importance, with both members achieving independent consensus, including CLPSL1 and CLPSL2 and ELF3 and ELF4.

The biological coherence observed here provides confidence that attention-derived importance reflects meaningful biological signal, while leaving detailed mechanistic validation and experimental follow-up to domain-focused studies.

### 3.7 Interpretable failure modes reveal biological boundaries

Post-hoc analysis of patient-level classification errors revealed that model failures concentrated at biologically plausible subtype boundaries rather than distributing randomly across classes. Of 352 held-out patients, 208 were correctly classified by all five ensemble models and 88 were misclassified by a majority of models. The greatest classification difficulty arose in the HER2-enriched and Luminal A classes, while Basal-like tumors were classified most consistently.

The dominant failure modes involved transcriptionally adjacent subtype boundaries. Luminal A tumors were most often confused with Normal-like or Luminal B tumors, whereas Luminal B tumors were most often confused with Luminal A. This pattern is consistent with ambiguity along the luminal differentiation axis, where expression profiles vary continuously between lower-risk luminal, higher-risk luminal, and Normal-like transcriptional states.

Analysis of chronically misclassified patients showed that recurrent errors were associated with subtype-mimicking expression patterns. Luminal B tumors misclassified as Luminal A showed significant copy-number differences involving CYP4X1, CYP4Z2P, and CSDE1 after FDR correction, while HER2-enriched tumors misclassified as Luminal B showed altered expression of CDC42EP5, MUCL1, and KRT81. Basal tumors misclassified as Normal-like showed expression shifts in MUCL1, COL4A5, BX647938, MAP3K21, and CYP4X1, consistent with atypical molecular profiles rather than random model instability.

Copy-number analysis provided additional context without identifying a single global driver of misclassification. Of the 106 consensus genes, 77 showed significant CNA-expression correlations after FDR correction, including CHCHD7 and TPD52, but no consensus gene showed a significant global association between CNA state and misclassification after multiple-testing correction. Copy-number alterations thus appear most informative for interpreting specific failure modes rather than explaining model errors at the population level.

These patterns suggest the model fails primarily at biologically meaningful subtype boundaries, particularly along the luminal and HER2-Luminal B axes, and that expression-only inference in these cases may benefit from additional genomic or pathological review.

### 3.8 Limitations and scope

Several limitations should be considered when interpreting these results. First, the framework depends on the quality and completeness of the biological networks used to define graph structure. Protein interaction, co-expression, and pathway databases are incomplete and context dependent, and errors or omissions may influence learned attention patterns. While ensemble consensus reduces sensitivity to individual edges, the discovery process remains constrained by available prior knowledge.

Second, the expressivity of message passing graph models remains inherently local. While attention mechanisms and multi-hop aggregation enable flexible weighting of neighborhood information, they do not fully overcome known limitations in capturing long-range dependencies or distinguishing certain graph structures. Deeper architectures or alternative aggregation strategies could extend context further, but often at the cost of increased complexity and reduced interpretability.

Third, attention weights are used here as proxies for feature importance rather than as causal attributions. While extensive statistical validation supports their stability and biological coherence, attention should not be interpreted as evidence of direct regulatory influence. The framework is therefore best viewed as a tool for prioritizing candidate biomarkers rather than for inferring mechanistic causality.

Fourth, the analysis is limited to transcriptomic data from a single cancer type and a single cohort. External validation on independent cohorts such as TCGA-BRCA is a necessary next step and is reserved for future work. Although the methodological principles are general, the specific biomarkers and network structures identified here may not transfer directly to other diseases, data modalities, or experimental platforms without retraining and validation.

Fifth, while interpretability was treated as a primary design objective throughout the pipeline, this choice entails trade-offs. The focus on transparent architectures and deployable downstream models may limit absolute predictive performance compared to more complex alternatives. This trade-off was intentional and reflects the goals of reproducible biomarker discovery rather than performance optimization alone.

Together, these limitations define the scope of the present work as a framework for stable and interpretable biomarker discovery under uncertainty, intended to complement rather than replace biological validation, experimental investigation, and clinical decision making.

## 4 Conclusions

This study frames biomarker discovery as a problem of stability, interpretability, and reproducibility rather than predictive performance alone. By combining network-based representation, permutation-equivariant learning, attention-driven attribution, and ensemble consensus, the framework demonstrates how robust molecular signals can be extracted from high-dimensional biological data while remaining transparent and auditable. The identification of terminal network reporters as stable biomarkers, and the subsequent distillation of graph-derived knowledge into simple deployable models, illustrate a principled pathway from complex learning systems to practical clinical tools.

These results suggest that instability in biomarker discovery reflects not only biological noise or cohort heterogeneity, but also mismatches between data structure and model inductive bias. Aligning learning architectures with the relational and symmetric properties of biological systems reduces solution degeneracy and improves reproducibility without sacrificing interpretability. In this context, ensembles serve not as performance optimizers but as mechanisms for filtering model-specific variance arising from stochastic training.

While the present analysis focuses on transcriptomic subtyping in breast cancer, the underlying principles are not disease-specific. Network-informed, interpretable learning frameworks provide a general foundation for stable biomarker discovery across molecular profiling tasks where reproducibility is essential. Future work should extend this approach across diverse datasets, modalities, and clinical contexts, integrating experimental validation to confirm mechanistic hypotheses and external cohort evaluation to establish generalizability.

Ultimately, the framework presented here establishes a conceptual and methodological basis for treating biomarker discovery as a structured inference problem grounded in biological coherence. In this framing, transparency and reproducibility are not secondary considerations but first-class objectives alongside predictive accuracy.

## 5 Methods

### 5.1 Dataset and cohort definition

Gene expression and clinical annotation data were obtained from the METABRIC breast cancer cohort [42] via cBioPortal [43]. Claudin-low and unclassified samples were excluded to restrict analysis to the five canonical PAM50 intrinsic subtypes [25], yielding a final cohort of 1,756 primary breast tumor samples spanning Luminal A, Luminal B, HER2-enriched, Basal-like, and Normal-like classes.

Samples were partitioned into development (80%, n=1,404) and holdout (20%, n=352) sets via stratified sampling prior to any model training or feature selection. All subtype labels were treated as categorical outcomes for multi-class classification.

### 5.2 Biologically informed gene selection

To reduce instability arising from high-dimensional feature spaces and correlated transcriptional signals, we constrained the biomarker search space using three complementary gene selection strategies, each reflecting a distinct inductive bias regarding the source of biologically meaningful signal.

The first strategy is data-driven, retaining 1,570 genes exceeding a variance threshold under the assumption that strong transcriptional dynamics are more likely to reflect subtype-specific biological processes. This approach prioritizes empirical signal but does not explicitly incorporate prior biological knowledge.

The second strategy is knowledge-driven, restricting the gene set to 1,162 curated cancer-associated genes from OncoKB [44]. This selection embeds expert knowledge directly into the modeling process, favoring interpretability and biological plausibility over purely data-driven signal strength, but may omit context-specific reporters that are not themselves canonical cancer drivers.

The third strategy forms a hybrid gene set defined as the union of the data-driven and knowledge-driven selections, comprising 2,594 genes, preserving high-variance transcriptional reporters while ensuring coverage of known oncogenic pathways and regulatory hubs.

All subsequent graph construction, model training, and ensemble analysis were performed using these predefined gene sets, with gene selection conducted exclusively on the training data and held fixed across all models within an ensemble to ensure that downstream stability reflects learning dynamics rather than variation in feature availability.

### 5.3 Graph construction and node features

Each patient sample was represented as a gene-level graph in which nodes correspond to genes and edges encode known or inferred biological relationships, with graph topology held fixed across patients while node features varied with individual transcriptional states.

Three complementary network modalities were integrated to capture distinct aspects of gene-gene relationships. Protein-protein interaction edges were derived from STRING with a confidence threshold *≥* 900 [20], representing physical molecular associations. Pathway edges were constructed from the top 100 KEGG MEDICUS pathways [21], encoding functional relationships defined by prior biological knowledge. Co-expression edges were computed from the training cohort using Pearson correlation with false discovery rate correction (FDR *<* 0.01), with soft-thresholding parameters detailed in the Supplementary Methods [45]. These three edge types were treated as distinct relational channels within a unified multi-relational graph, with edge sets shared across patient graphs and node features varying by sample.

Node features included normalized gene expression values and topological descriptors derived from the global network structure, comprising node degree, betweenness centrality, clustering coefficient, and closeness centrality. These descriptors summarize network position rather than define network connectivity and were computed once on the global network, remaining constant across all patient graphs while expression values varied by sample.

### 5.4 Graph Attention Network architecture

Learning over patient-specific gene graphs was performed using Graph Attention Networks, selected for their ability to integrate relational information while providing gene-level interpretability through attention weights. Unlike convolution-based graph models that apply fixed aggregation rules, attention mechanisms enable adaptive weighting of neighboring nodes during message passing.

Modality-specific linear projections first transform gene expression values and topological descriptors each to 256-dimensional representations, which are concatenated to form 512-dimensional node embeddings. Three parallel GAT layers then process protein-protein interaction, co-expression, and KEGG pathway networks independently, each employing 8 attention heads producing 64-dimensional outputs per head.

Let *G* = (*V, E*) denote a gene graph with node set *V* and edge set *E*, where each node *i ∈ V* is associated with a feature vector **h***_i_*. At each layer, node representations are updated by aggregating information from their neighbors using learned attention coefficients. For a given node *i*, attention scores with respect to each neighbor *j ∈ N* (*i*) are computed as

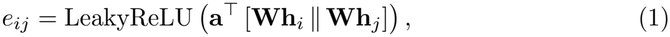

where **W** is a shared linear transformation, **a** is a learnable attention vector, and ∥ denotes concatenation. These scores are normalized across the neighborhood of node *i* using a softmax function to obtain attention coefficients

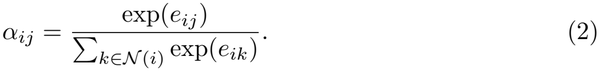

The updated node representation is then computed as a weighted sum of transformed neighbor features,

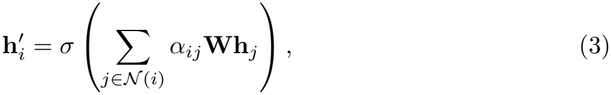

where *σ*(*·*) denotes a nonlinear activation function.

To stabilize learning and increase expressivity, multi-head attention was employed, with outputs from multiple independent attention mechanisms aggregated at each layer. This formulation preserves permutation equivariance at the node level, ensuring that reordering gene labels results in a corresponding reordering of learned representations rather than a change in function.

Following attention-based aggregation, node representations were refined through three parallel two-layer GraphSAGE blocks, each processing messages along one edge type. GraphSAGE layers provide additional neighborhood aggregation capacity without introducing a second set of learned attention weights, allowing the downstream importance analysis to attribute gene-level contributions exclusively to the GAT attention mechanism. Global mean pooling then aggregated node embeddings into a single 512-dimensional graph embedding per patient, applied only after node-level reasoning was complete to ensure that invariance was introduced exclusively at the stage where individual gene correspondence is no longer required. A three-layer MLP classifier transformed this embedding through 512 *→* 512 *→* 256 *→* 5 dimensions, with softmax producing final probabilities over the five molecular subtypes.

### 5.5 Training procedure and ensemble construction

Models were trained independently using identical architectures and fixed graph structure, with stochasticity introduced through data partitioning and parameter initialization. This design enables assessment of feature stability across training instances rather than reliance on a single fitted model. All training procedures were confined to the development set, with the holdout set fully isolated from model fitting, selection, and ranking.

An ensemble of five models was constructed using stratified 5-fold cross-validation on the development set (n=1,404). Each model was trained from scratch on its respective training partition and evaluated only within that partition during training. No information was shared across models, ensuring that ensemble aggregation reflects independent learning trajectories rather than correlated optimization paths.

The five models saved from each fold of this procedure collectively form the ensemble used for all subsequent attention aggregation and biomarker discovery analyses.

### 5.6 Attention aggregation and biomarker ranking

Unlike static feature selection methods, graph attention networks generate dynamic, instance-specific weights during inference. To identify reproducible gene-level importance signals, attention coefficients were extracted from all trained models and aggregated across patients, network modalities, and ensemble members. Attention values were treated as quantitative evidence reflecting how strongly information propagates through specific gene–gene relationships during message passing.

Raw attention values are inherently biased toward highly connected genes, as nodes with many neighbors accumulate attention through connectivity alone. To correct for this topological bias, attention coefficients were normalized by the degree of the target gene using square-root scaling,

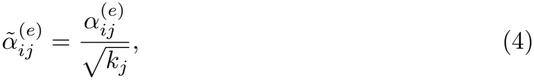

where 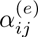 denotes the attention coefficient for edge (*i, j*) in network modality *e*, and *k_j_* is the total degree of gene *j* in the global multi-relational network. Square-root normalization follows the symmetric degree normalization convention introduced for graph convolutional networks [46], adapted here to correct for topological bias in attention coefficients.

Degree-normalized attention values were then aggregated at the gene level within each model by averaging across incident edges and valid network modalities, producing a single importance score per gene per model. Genes were scored only in network modalities where sufficient attention observations were available, preventing spurious rankings driven by sparse connectivity.

Ensemble consensus was established using a vote-based ranking strategy. Within each model, genes were ranked by their aggregated attention scores, and a gene received a vote if it ranked among the top 100 candidates for that model. A threshold of three votes was selected to require majority consensus across the five-model ensemble, ensuring that candidate biomarkers are supported by more independent models than not. Final consensus rankings were determined primarily by vote count across the ensemble, with average attention scores used only to resolve ties.

Genes achieving ensemble consensus were further analyzed using two complementary ranking strategies. The first strategy, referred to as mechanistic ranking, prioritizes reproducibility across models, ordering genes hierarchically by ensemble vote count with average degree-normalized attention serving as a secondary criterion for tie resolution. The second strategy, referred to as diagnostic ranking, prioritizes subtype-specific differentiation, ordering genes by attention range defined as the difference between the maximum and minimum subtype-specific mean attention values across molecular subtypes.

### 5.7 Translation to diagnostic panel and validation framework

To assess whether knowledge extracted from graph-based models can be transferred into deployable diagnostic tools, we performed a proof-of-concept distillation of ensemble-derived biomarkers into simple classifiers. This step was designed to evaluate whether stable, interpretable signals identified by graph attention networks retain utility when removed from the graph context, rather than to optimize clinical performance.

High-consensus genes identified by the ensemble were used as candidate features for downstream panel construction, with genes incrementally selected according to rank order for each ranking strategy to form candidate panels of varying size. All panel development and evaluation procedures were confined to the development set (n=1,404), with the holdout set (n=352) reserved exclusively for final assessment.

Panel evaluation employed a 5×3 nested cross-validation framework (five outer folds, three inner folds) to prevent selection bias. The outer loop provided unbiased performance estimates across data partitions, while the inner loop was used for model and panel size selection. Simple, interpretable classifiers were prioritized to emphasize transparency and ease of deployment. Feature combinations and classifier types were compared within this framework, and optimal configurations were selected independently for each ranking strategy based on cross-validated balanced accuracy.

Following nested cross-validation, the selected panel configuration was retrained on the full development set and evaluated once on the isolated holdout set. Performance uncertainty was quantified using bootstrap resampling to obtain confidence intervals for standard classification metrics. This procedure ensures that reported performance reflects generalization rather than optimization artifacts.

## Data availability

[Insert the repository accessions, persistent identifiers, controlled-access data statement, or a statement that all data supporting the findings are included in the article and supplementary information.]

## Code availability

[Insert the code repository URL, DOI, release version, access conditions, and any dependencies required to reproduce the analysis.]

## Acknowledgements

[Insert brief acknowledgements and grant numbers, if applicable.]

## Author contributions

[Insert author contribution statement.]

## Supplementary information

[Insert a short statement describing the supplementary information, source data, extended data, or supplementary software supplied with the manuscript.]

## Extended Data

**Table 1.** Pairwise model agreement in top 100 gene selection across 5-fold ensemble. Jaccard similarity coefficients and overlap counts quantify reproducibility of attention-based gene selection across independently trained models. High agreement (mean Jaccard 0.688, range 0.587–0.802) demonstrates that vote-based consensus integrates genuinely distinct model perspectives while maintaining substantial agreement on core biomarker signals. Models are ordered by cross-validation fold (1–5).

| **Model Pair** | **Jaccard Similarity** | **Overlap Count** |
|---|---|---|
| Model 1 vs Model 2 | 0.802 | 89 |
| Model 1 vs Model 5 | 0.786 | 88 |
| Model 2 vs Model 3 | 0.770 | 87 |
| Model 2 vs Model 5 | 0.739 | 85 |
| Model 4 vs Model 5 | 0.667 | 80 |
| Model 1 vs Model 4 | 0.653 | 79 |
| Model 1 vs Model 3 | 0.626 | 77 |
| Model 2 vs Model 4 | 0.626 | 77 |
| Model 3 vs Model 4 | 0.626 | 77 |
| Model 3 vs Model 5 | 0.587 | 74 |
| **Summary Statistics** |  |  |
| Mean Jaccard Similarity | 0.688 | – |
| Median Jaccard Similarity | 0.660 | – |
| Range | 0.587 – 0.802 | 74 – 89 |
| Mean Overlap Count | – | 81 |

**Table 2.** Regulatory hubs with multiple consensus gene connections. Fourteen hubs connect to two or more consensus genes, providing built-in validation through redundant reporters of the same regulatory state. This hub redundancy pattern indicates the model systematically identified multiple independent reporters for critical cancer pathways rather than randomly selecting genes. Hub degree represents connectivity in the global 2,594-gene network. Hubs are ordered by number of connected consensus genes.

| **Hub Gene** | **Connections** | **Connected Consensus Genes** |
|---|---|---|
| *Triple Redundancy (3 reporters per hub)* |  |  |
| MLPH | 3 | BTG3, LDHB, MYO5A |
| SFRP1 | 3 | FMO2, MOB3B, WIF1 |
| *Dual Redundancy (2 reporters per hub)* |  |  |
| ESR1 | 2 | NR2E3, SOX11 |
| EGFR | 2 | ERRFI1, LAPTM4B |
| MAPK3 | 2 | DUSP2, DUSP5 |
| FOXA1 | 2 | BX647938, MAP3K21 |
| HDAC1 | 2 | ELMSAN1, ZBTB7A |
| ITGB1 | 2 | CHAD, NPNT |
| CBL | 2 | SORBS2, TCN1 |
| SS18 | 2 | SSX1, SSX4 |
| PEG10 | 2 | PEG3, SGCE |
| STEAP1 | 2 | STEAP1B, STEAP2 |
| CYP4Z1 | 2 | CYP4X1, CYP4Z2P |
| CST2 | 2 | CST1, CST5 |

**Table 3.** Complete consensus gene set with topological and attention metrics. All 106 genes achieving vote count *≥*3 across the 5-fold ensemble, ranked by vote count then average attention score. Architecture types: Hub-Terminal (HT; degree 1, connects to a regulatory hub not itself a consensus gene), Isolated Pair (IP; both members in consensus, bidirectional degree-1 connection), Closed Module (CM; terminal node connecting to a degree-2 hub whose only connections are consensus genes). Network participation indicates the edge type from which attention was primarily derived. Dual-network genes (S100A14, S100A16) received attention through both PPI and COEXP edges.

| **Gene** | **Votes** | **Avg Attn** | **Network** | **Hub** | **Arch.** |
|---|---|---|---|---|---|
| NR2E3 | 5 | 0.916 | COEXP | ESR1 | HT |
| SOX11 | 5 | 0.900 | COEXP | ESR1 | HT |
| ERRFI1 | 5 | 0.768 | PPI | EGFR | HT |
| LAPTM4B | 5 | 0.767 | PPI | EGFR | HT |
| CITED1 | 5 | 0.765 | PPI | EP300 | HT |
| DUSP2 | 5 | 0.764 | PPI | MAPK3 | HT |
| CHAD | 5 | 0.762 | PPI | ITGB1 | HT |
| KIAA1549 | 5 | 0.760 | PPI | BRAF | HT |
| MSMB | 5 | 0.760 | PPI | GZMK | HT |
| ARID3A | 5 | 0.760 | PPI | TP53 | HT |
| DUSP5 | 5 | 0.758 | PPI | MAPK3 | HT |
| NPNT | 5 | 0.756 | PPI | ITGB1 | HT |
| ATP5MK | 5 | 0.754 | PPI | ATP5F1C | HT |
| BX647938 | 5 | 0.754 | COEXP | FOXA1 | HT |
| SLC4A11 | 5 | 0.751 | PPI | COL8A2 | HT |
| MAP3K21 | 5 | 0.751 | COEXP | FOXA1 | HT |
| ACP5 | 5 | 0.749 | PPI | CTSK | HT |
| PARP3 | 5 | 0.749 | PPI | GZMB | HT |
| HIRA | 5 | 0.748 | PPI | H3-3B | HT |
| BTG3 | 5 | 0.748 | COEXP | MLPH | HT |
| KSR2 | 5 | 0.747 | PPI | MAP2K1 | HT |
| LDHB | 5 | 0.746 | COEXP | MLPH | HT |
| FAT1 | 5 | 0.744 | PPI | CTNNB1 | HT |
| ALCAM | 5 | 0.743 | PPI | CD6 | HT |
| DLK1 | 5 | 0.738 | PPI | IGF2 | HT |
| CSDE1 | 5 | 0.734 | PPI | PABPC1 | HT |
| ZFHX3 | 5 | 0.731 | PPI | RUNX3 | HT |
| PHLDA1 | 5 | 0.728 | PPI | AURKA | HT |
| COX7A1 | 5 | 0.724 | PPI | UQCRH | HT |
| IRF2 | 5 | 0.723 | PPI | IRF1 | HT |
| CLDN1 | 5 | 0.721 | PPI | F11R | HT |
| TNFSF13 | 5 | 0.720 | PPI | TNFRSF17 | HT |
| ZBTB7A | 5 | 0.717 | PPI | HDAC1 | HT |
| ELMSAN1 | 5 | 0.710 | PPI | HDAC1 | HT |
| TCN1 | 5 | 0.708 | PPI | CBL | HT |
| NCALD | 5 | 0.703 | PPI | CLTC | HT |
| SORBS2 | 5 | 0.702 | PPI | CBL | HT |
| TNFRSF11A | 5 | 0.700 | PPI | TRAF2 | HT |
| GRPR | 5 | 0.700 | PPI | GRP | HT |
| PTPRS | 5 | 0.686 | PPI | NTRK3 | HT |
| H19 | 5 | 0.679 | COEXP | PDGFRB | HT |
| NR2F1 | 5 | 0.677 | PPI | BCL11B | HT |
| FBXO31 | 5 | 0.675 | PPI | CCND1 | HT |
| MOB3B | 5 | 0.631 | COEXP | SFRP1 | HT |
| RGS5 | 5 | 0.630 | PPI | GNAQ | HT |
| FMO2 | 5 | 0.626 | COEXP | SFRP1 | HT |
| KLK11 | 5 | 0.601 | COEXP | KLK12 | HT |
| SGCE | 5 | 0.558 | PPI | PEG10 | CM |
| PEG3 | 5 | 0.551 | PPI | PEG10 | CM |
| CST1 | 5 | 0.549 | PPI | CST2 | CM |
| SOWAHA | 5 | 0.548 | COEXP | SHROOM1 | HT |
| STEAP2 | 5 | 0.541 | PPI | STEAP1 | CM |
| STEAP1B | 5 | 0.536 | COEXP | STEAP1 | CM |
| ANO1 | 5 | 0.532 | PPI | CLCA2 | IP |
| GUSBP2 | 5 | 0.525 | COEXP | SMA4 | HT |
| SCGN | 4 | 0.660 | COEXP | SNAP25 | HT |
| MYO5A | 4 | 0.634 | PPI | MLPH | HT |
| HOXB-AS3 | 4 | 0.603 | COEXP | HOXB5 | HT |
| CDC42EP5 | 4 | 0.597 | PPI | CDC42 | HT |
| SMYD3 | 4 | 0.597 | PPI | HSP90AA1 | HT |
| IL17RB | 4 | 0.587 | PPI | IL17RD | HT |
| PDE5A | 4 | 0.583 | PPI | GMPS | HT |
| SSX1 | 4 | 0.577 | PPI | SS18 | HT |
| SSX4 | 4 | 0.573 | PPI | SS18 | HT |
| WIF1 | 4 | 0.556 | PPI | SFRP1 | HT |
| FOXL2 | 4 | 0.550 | PPI | SMAD3 | HT |
| NR2F2 | 4 | 0.543 | PPI | BCL11A | HT |
| MUCL1 | 4 | 0.531 | PPI | SCGB2A2 | HT |
| INSM1 | 4 | 0.531 | COEXP | SYP | HT |
| CYP4X1 | 4 | 0.525 | COEXP | CYP4Z1 | CM |
| TPD52 | 4 | 0.524 | PPI | MAL2 | IP |
| CHCHD7 | 4 | 0.524 | PPI | PLAG1 | IP |
| LYPD6B | 4 | 0.523 | COEXP | LYPD6 | HT |
| S100A14 | 4 | 0.517 | PPI, COEXP | S100A16 | IP |
| HNF1B | 4 | 0.515 | PPI | HNF1A | IP |
| CMTM8 | 4 | 0.512 | PPI | CMTM7 | IP |
| EXT2 | 4 | 0.510 | PPI | EXT1 | IP |
| ANKRD20A4 | 4 | 0.509 | COEXP | ANKRD20A11P | IP |
| PLAG1 | 4 | 0.508 | PPI | CHCHD7 | IP |
| CLCA2 | 4 | 0.508 | PPI | ANO1 | IP |
| ELF3 | 4 | 0.507 | PPI | ELF4 | IP |
| HNF1A | 4 | 0.507 | PPI | HNF1B | IP |
| MAL2 | 4 | 0.507 | PPI | TPD52 | IP |
| SLC4A8 | 4 | 0.505 | COEXP | GALNT6 | IP |
| ELF4 | 4 | 0.505 | PPI | ELF3 | IP |
| AZGP1 | 4 | 0.504 | PPI | PIP | IP |
| S100A16 | 4 | 0.498 | PPI, COEXP | S100A14 | IP |
| CAP2 | 3 | 0.524 | COEXP | RBM24 | HT |
| KRT86 | 3 | 0.516 | COEXP | KRT81 | IP |
| CLPSL1 | 3 | 0.514 | COEXP | CLPSL2 | IP |
| COL4A5 | 3 | 0.514 | PPI | CD44 | HT |
| NADK | 3 | 0.513 | COEXP | MTOR | HT |
| CST5 | 3 | 0.513 | COEXP | CST2 | CM |
| SERHL2 | 3 | 0.509 | COEXP | ABCC11 | HT |
| RAB35 | 3 | 0.503 | PPI | DENND1B | IP |
| CYP4Z2P | 3 | 0.503 | COEXP | CYP4Z1 | CM |
| GALNT6 | 3 | 0.502 | COEXP | SLC4A8 | IP |
| KRT81 | 3 | 0.502 | COEXP | KRT86 | IP |
| CMTM7 | 3 | 0.499 | PPI | CMTM8 | IP |
| DENND1B | 3 | 0.498 | PPI | RAB35 | IP |
| ANKRD20A11P | 3 | 0.497 | COEXP | ANKRD20A4 | IP |
| PIP | 3 | 0.497 | PPI | AZGP1 | IP |
| CLPSL2 | 3 | 0.495 | COEXP | CLPSL1 | IP |
| EXT1 | 3 | 0.492 | PPI | EXT2 | IP |
| S100A1 | 3 | 0.483 | PPI | ANXA2 | HT |
| HOXC13 | 3 | 0.483 | COEXP | HOTAIR | HT |

